# An agentic AI system for reproducible multi-omics-based discovery

**DOI:** 10.64898/2026.12.28.777166

**Authors:** Richard A. Schäfer, Yangyang Li, Rendong Yang

## Abstract

Genomic analyses often start with a position and follow relationships between distant features. For example, interpreting a rearrangement may require linking its breakpoints to regulatory elements, target genes, and tumour expression profiles. We developed `genogrove`, an interval B+ tree with a directed graph that supports both coordinate searches and traversal of typed links. In simulated overlap benchmarks, query times at 100,000 reference intervals were within a factor of two of the fastest tool tested. An AI agent, `canopy`, translates natural-language questions into programs that query the index in a sandbox. It records the code and outputs against checksum-verified data so that users can inspect how an answer was obtained. In a separate analysis using fixed programs, we tested 36,250 gene–cohort pairs across 25 tumour cohorts. Of 148 associations with higher expression near a distal rearrangement (nominal *P <* 0.001), 109 (74%) involved copy-number gain in at least half of the carriers. Of 20 positive associations at a false discovery rate below 0.1, five could be retested after excluding carriers with gains. Associations for *IGF2BP3* in thyroid cancer and *BCL2* in lymphoma remained significant.

## Main

A rearrangement can bring a distant enhancer close to a gene. To investigate whether the gene is more highly expressed in tumours carrying the rearrangement, researchers must locate the breakpoints, trace the junction to its partner locus and match expression and copy number to the same tumours (Dixon et al., 2018; Li et al., 2020). Genomic coordinates identify nearby features, whereas explicit links identify distant partners. The same combination arises when tracing the exons shared by transcript isoforms (Xu et al., 2021) or connecting enhancers to promoters through chromatin loops (Popay and Dixon, 2022) or pairing the two RNA segments of an RNA-RNA interaction (Guil and Esteller, 2015; Schönberger et al., 2018; Schäfer and Voß, 2021). Many widely used genomic tools focus on interval arithmetic. `bedtools` (Quinlan and Hall, 2010) established a comprehensive vocabulary for set operations, `BEDOPS` (Neph et al., 2012) introduced a sort-based framework for large data, and simplified structures such as the implicit interval tree in `bedtk` (Li and Rong, 2021) and the augmented interval list in `AIList` (Feng et al., 2019) deliver superior query performance (Schäfer and Yang, 2025). These tools, however, treat intervals as independent records. Tools that model relationships, in turn, are limited in scope or lack efficient coordinate operations. `InteractionSet` represents only pairwise interactions between regions (Lun et al., 2016), and `GenomicFeatures` builds a transcript database with fixed parent–child relationships that cannot be extended by user-defined edges (Law). Generic graph databases such as `Neo4j` (Miller, 2013) and genomic knowledge graphs such as `GenomicKB` (Feng et al., 2023) offer flexible traversal but lack native interval semantics, so range queries require additional indexing to combine overlaps with graph traversal. Multi-omics frameworks such as `MOFA+` (Argelaguet et al., 2020), `mixOmics` (Rohart et al., 2017) and `MultiAssayExperiment` (Ramos et al., 2017) focus on integrating assays across samples. Here we focus on how to connect features across assays by genomic position and by explicit relationships.

The sequence of lookups often depends on the records returned at each step. Large language model (LLM) agents can translate a research question into executable code (Gao et al., 2024). Biomedical systems include general-purpose platforms such as `Biomni` (Huang et al., 2026) and `ToolUniverse` (Gao et al., 2025), as well as agents for omics analysis such as `AutoBA` (Zhou et al., 2024) and `GenoMAS` (Liu et al., 2025).

When an agent assembles genomic analyses from separate files, each generated program must reconcile coordinate conventions, identifiers and data releases. A mismatch can yield an empty result even when the program runs successfully. Changes in prompts and data processing can also affect the analysis (Feng et al., 2026). Storing relationships once in a shared index reduces the number of joins the agent must reconstruct. Recording the program, its inputs and its outputs then allows users to inspect the steps behind an answer. We developed `genogrove`, a general-purpose indexing library that augments an interval B+ tree with a directed graph overlay, so that genomic intervals and the relationships between them are queryable in a single structure. Initially developed as underlying indexing structure for pan-transcriptome analysis (Schäfer et al., 2026), it serves as substrate for agentic analysis. On this substrate, we built `canopy`, an agentic system that translates a natural-language research question into code that runs against the index. Every dataset is pinned by its checksum and every answer is returned with the trace of the calls that produced it, so that an analysis can be inspected and repeated. We configured `canopy` to query a multi-omics index that places independent data resources on one coordinate backbone, the GENCODE reference annotation (Mudge et al., 2025). On this backbone we attach candidate *cis*-regulatory elements (Moore et al., 2026), enhancer–gene regulatory interactions (Gschwind et al., 2026), H3K27ac HiChIP chromatin loops from primary tumours (Yost et al., 2025), and somatic structural variants, gene expression and copy number from the PCAWG cohorts (Li et al., 2020; The ICGC/TCGA Pan-Cancer Analysis of Whole Genomes Consortium, 2020). We used fixed programs over the underlying data tables to screen 25 PCAWG cohorts for associations between distal rearrangements and gene expression. We then examined how often carriers also had copy-number gains at the affected genes.

### Indexing genomic intervals and their relationships

We designed `genogrove` by coupling two complementary concepts into a single data structure (Fig. 1a,b), a spatial index layer and a directed graph overlay. In the spatial layer, intervals are organized by genomic coordinates into separate interval B+ trees for each index that typically corresponds to a chromosome. Within a tree, the intervals reside in the leaf nodes, each pairing an interval with optional associated data. The leaves are linked into an ordered chain so that a query can walk contiguous results without re-descending from the root. Internal nodes store aggregated bounding ranges that summarize the intervals beneath them. For an order of *k*, each internal node holds up to *k* − 1 keys and *k* children. In the directed graph overlay, edges are layered over the same leaf keys: each edge connects a source key to a target key and may carry typed metadata, which can be used to encode a user-defined relationship. Edges may connect keys within an index, across indices, or across chromosomes, and the overlay can also hold keys that belong to no tree, so purely relational entities participate in traversals alongside indexed intervals. Because both layers operate over the same keys, a single query interleaves range lookups on the trees with edge traversals on the overlay. Every downstream capability rests on this property. Heterogeneous data attach to one coordinate axis this way, with containment expressed as alignment and every non-derivable relation as a typed edge, and a question that would otherwise be a chain of joins across tools becomes a single traversal of one index (Fig. 1c).

**Figure 1.**
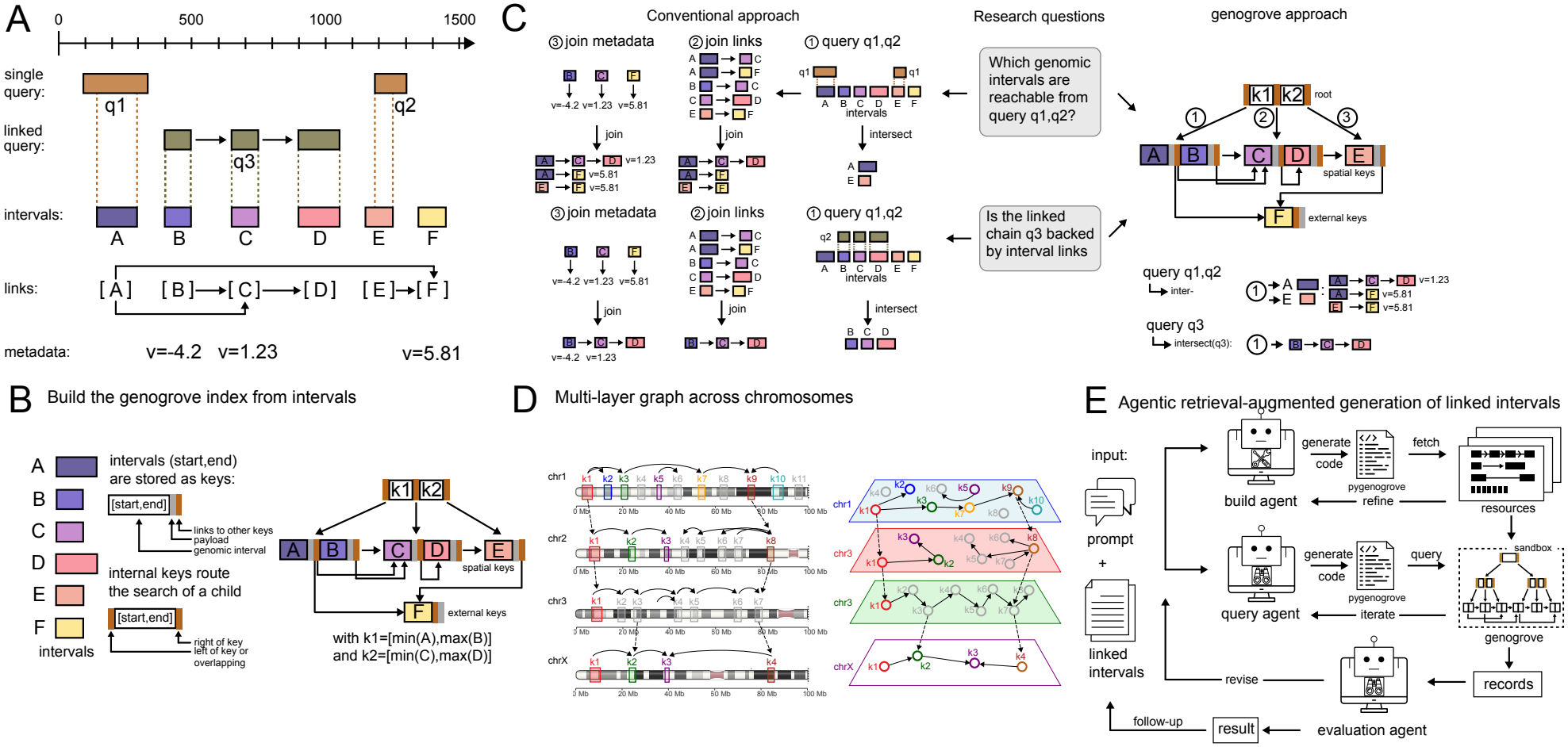
Linked intervals in one index, queried by an agent. **(A)** The data model. Intervals (A–F) lie on a coordinate axis, links connect them, and metadata values are attached to individual intervals. A query is either a set of single intervals (q1, q2) or a chain of linked intervals (q3). **(B)** Construction of the `genogrove` index. Each interval is stored as a key that carries its coordinates, its payload and its links to other keys. Spatial keys form the leaves of an interval B+ tree, whose internal keys hold the range covered by each child and route the search. External keys (F) lie outside the tree and are reached only through links. **(C)** Two research questions answered in two ways. The conventional approach (left) intersects the query with the intervals, then joins the result against a table of links and a table of metadata, as three separate steps. In `genogrove` (right), the query descends the tree to the overlapping keys and follows their links, and the linked intervals are returned together with their metadata. **(D)** The same structure at genome scale. Each chromosome has its own tree, and links run within a chromosome (solid) or between chromosomes (dashed), which yields a multi-layer graph with one layer per chromosome. **(E)** `canopy`. From a prompt and optional user-provided intervals, the agent generates `pygenogrove` code in three roles: it builds the index from fetched resources, queries it inside a sandbox, and evaluates the returned records, after which it either revises the query or reports the result. A follow-up question re-enters the same loop.

A `genogrove` index, which we refer to as a grove, can be constructed using three different modes: individual insertion of either unsorted or coordinate-sorted intervals, and bulk loading of a sorted set built bottom up (see Methods for a detailed description). Relationships are supplied alongside the intervals and resolved into typed edges, so a single index holds both. These operations are exposed through a command-line toolkit (`idx` to build, `intersect` to query) and through language bindings, and the result serializes into one reusable, zlib-compressed index built once and reloaded for repeated querying.

#### Agentic analysis over genogrove using canopy

Because the index exposes intervals and their relationships through a single query interface, it can serve as the substrate for a natural-language layer. `canopy` answers a question by translating it into executable queries and not by generating an answer from the language model directly (Fig. 1e). Given a question, the language model works in a loop with three tools: it attaches the layers of the cohorts that the question names, it builds user-provided files into the index, and it runs a short program against the `genogrove` Python API. Each program is executed on the loaded index inside a restricted sandbox (import allow-list, no network access, read access restricted to the pinned data and the user’s files, and limits on time, memory and output). The rows that the program prints are returned to the model, which then issues a further call or answers. The loop is capped at eight turns, after which `canopy` abstains. The trace records each tool call, its inputs and its outputs. A program can combine coordinate lookup (`intersect`) with edge traversal (for example, `get_edge_list`). If a variant overlaps an enhancer, the program can follow links to predicted target genes. If it overlaps an exon, the program can instead examine transcript structure. The model can revise a program after an execution error. A program that runs successfully can still select the wrong records.

The datasets available to a question are declared in a catalogue (Supplementary Table S1) rather than discovered on the open web. Each entry pins an immutable release by URL and checksum and declares its coordinate axis, its shape (values on existing keys, new intervals, or edges), the payload keys its records carry, and one line stating when a question implicates it. Layers whose content is static are baked into the distributed index — the GENCODE backbone and the cCRE registry — whereas cohort-specific layers are resolved per question: from the tissue or cell line named in the question, the host fetches only the enhancer–gene links, structural variants, chromatin loops, expression and copy number of the cohorts that question names and attaches them before the generated code runs, rather than materialising every biosample and tumour cohort up front. The layer descriptions in the prompt are generated from these declarations, so the agent’s view of the data cannot drift from what is loaded. Because the catalogue states what is loaded, the agent can also determine that a question is unanswerable with the data at hand — an isoform question with nothing loaded on the transcript axis — and say so instead of answering from the wrong axis. Catalogue entries are written by hand: the agent selects among them but never authors one, since deciding what the intervals in an unfamiliar file are, what its links mean, and which coordinate convention it follows is a harder problem with no reference to check against.

#### Performance against existing interval-query tools

We benchmarked `genogrove` on intersection queries against a representative set of interval tools: the full-featured `bedtools` (Quinlan and Hall, 2010), the simplified structures `bedtk` (Li and Rong, 2021) and `AIList` (Feng et al., 2019) that we previously found fastest for interval querying (Schäfer and Yang, 2025), and `GIGGLE` (Layer et al., 2018), the closest architectural comparator as it also indexes intervals with a B+ tree. Using the interval-data testing framework `segmeter` (Schäfer and Yang, 2025), we measured wall-clock query runtime for basic and complex queries on simulated data across input sizes that span four orders of magnitude, together with the other tools and configurations that `segmeter` supports (Fig. 2a,b). All tools returned the same overlaps as `bedtools` on these simulated queries.

**Figure 2.**
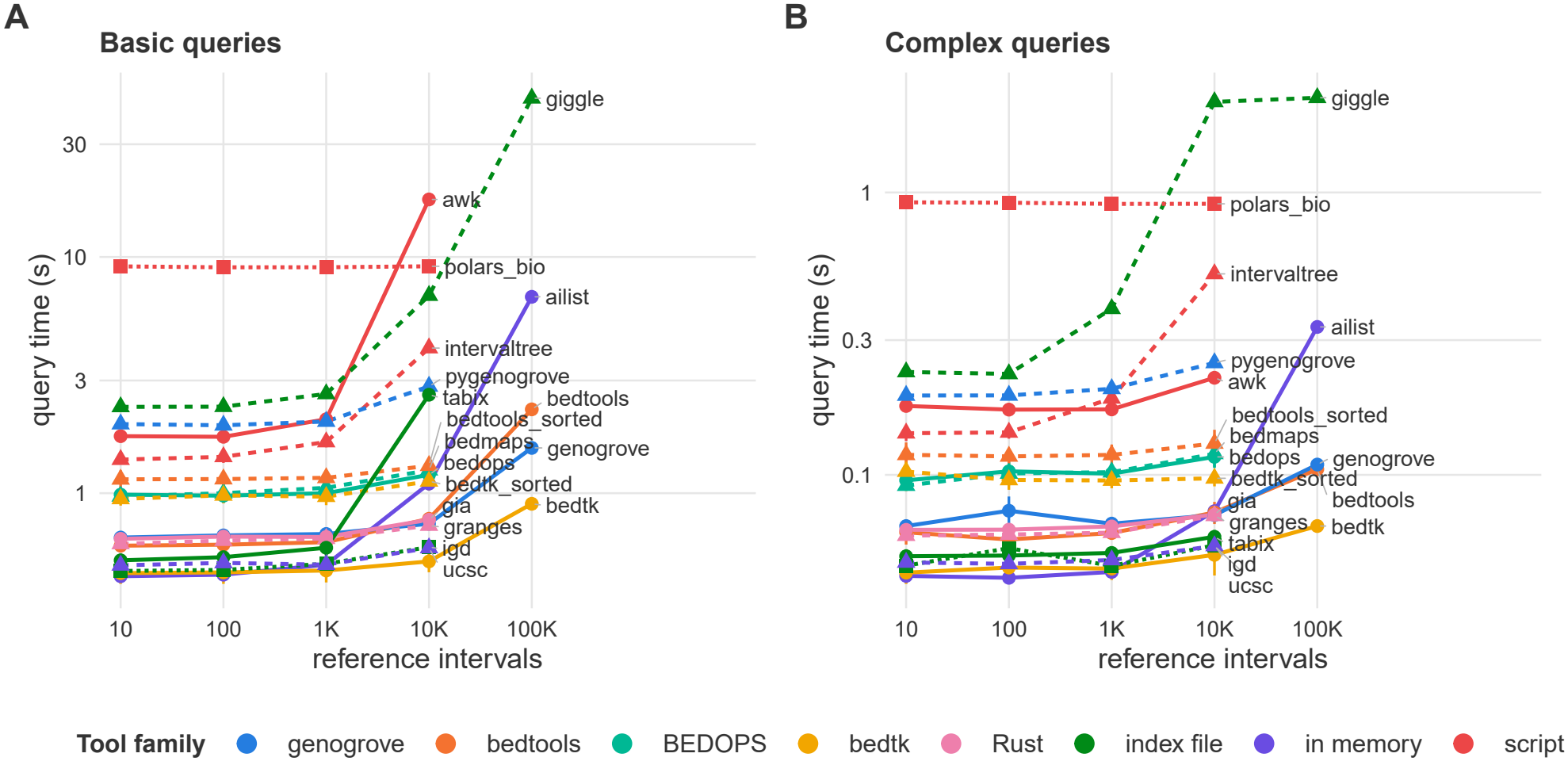
Query performance measured with segmeter. Wall-clock query time as a function of the number of reference intervals. **(A)** Basic queries: the sum over all basic query types. **(B)** Complex queries, in which one query covers several reference intervals. Colour marks the tool family; point shape and line type distinguish tools within a family, and each line is labelled at its last point. Points are means of three repeats, bars the standard error; both axes are logarithmic.

For up to 10^4^ reference intervals, the runtime of most tools is dominated by start-up and changes little with the input size; `genogrove` lies in the group of fast tools together with `bedtools` and the Rust implementations. Differences emerge at 10^5^ intervals. For basic queries, `genogrove` (1.6 s) was faster than `bedtools` (2.3 s) and `AIList` (6.8 s) and slower only than `bedtk` (0.9 s), whereas `GIGGLE` required 47 s (Fig. 2a). For complex queries, `genogrove` and `bedtools` were on par (0.11 s), behind `bedtk` (0.07 s) and ahead of `AIList` (0.33 s) and `GIGGLE` (2.2 s) (Fig. 2b). At this input size, `genogrove` was within a factor of two of `bedtk` for both query classes. These timings measure spatial queries on an index built without edges. The cost of loading or traversing a graph remains to be benchmarked.

#### Relational queries beyond spatial overlap

We built a grove on GRCh38 from the resources in the catalogue (Fig. 3). GENCODE v50 (Mudge et al., 2025) provides the backbone. From a gene, a `contains` edge leads to a transcript, a `first_exon` edge leads to its first exon and `next` edges follow the remaining exons in transcription order. The ENCODE Registry of cCREs V4 (Moore et al., 2026) adds 2,348,854 elements as intervals carrying their regulatory class (`PLS`, `pELS`, `dELS`, `CA`, `CA-CTCF`, `CA-H3K4me3`, `CA-TF`, `TF`); it adds no edges, since what a cCRE contributes to a query is an overlap target the interval layer already resolves. ENCODE-rE2G (Gschwind et al., 2026) adds the edges: enhancer→gene links across hundreds of biosamples, each carrying the biosample it was measured in, the element class, replicate support and the prediction score. Edges are materialised in both directions (`regulates` and `regulated_by`), because a variant-anchored question lands on an element and must traverse toward the gene, whereas a gene-anchored question traverses the other way. Two tumour layers attach as further edge types per cohort (Methods): PCAWG structural variants as `breakpoint_edge`s between the backbone nodes their breakends fall in, and TCGA H3K27ac HiChIP loops as `contact_edge`s between indexed 10 kb windows, so that a gene-anchored question can continue from regulation to rearrangement to physical contact over the same keys. The expression and the copy number of the same tumours attach per cohort as well (Methods). The pinned part of the index holds 4,204,002 keys — 78,733 genes and 2,348,854 cCREs in the trees, 644,292 transcripts and 1,132,123 exons as external keys — and 5,722,676 edges in a single serialized file, built once and opened in roughly a fifth of a second per process.

**Figure 3.**
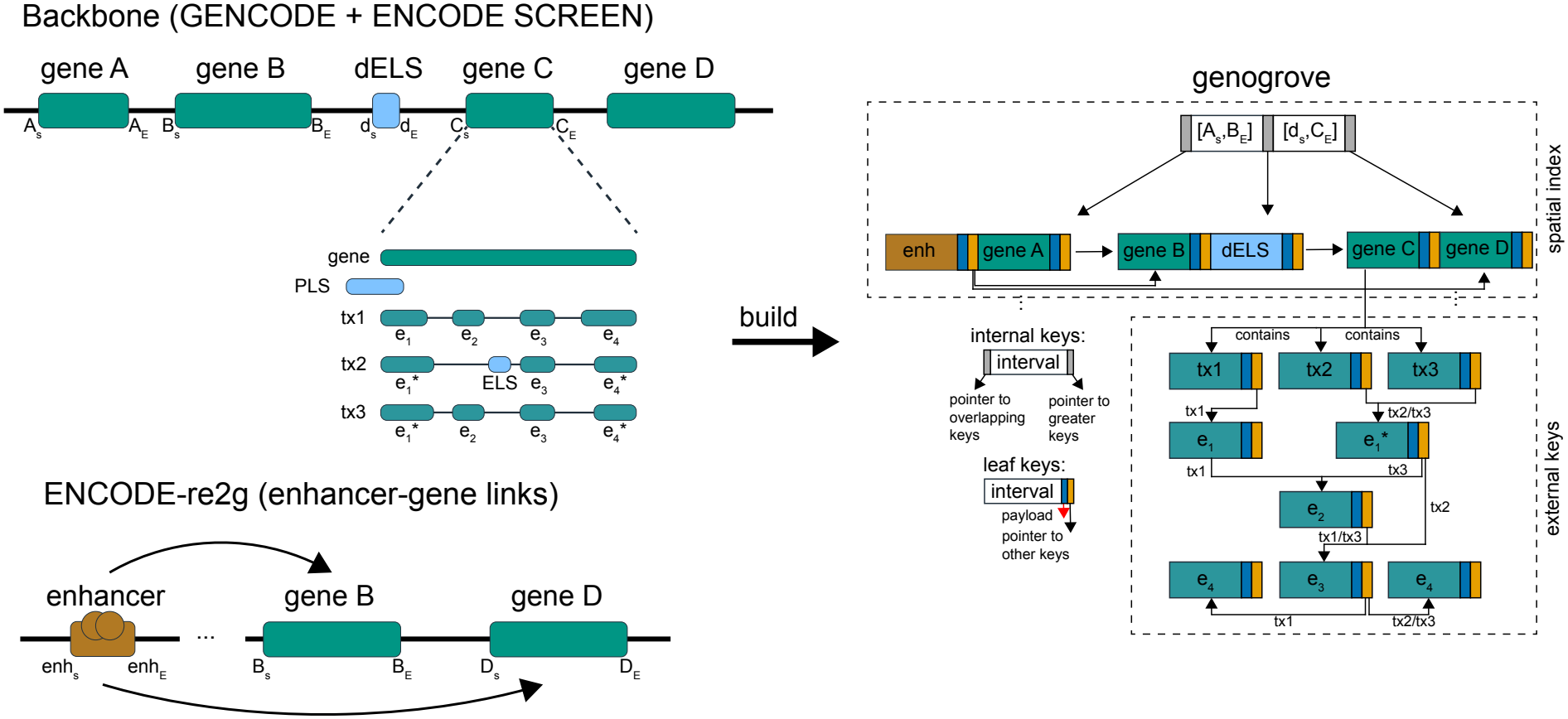
Building a multi-layer index from annotation and regulatory links. Left, the sources. The backbone places GENCODE genes and ENCODE candidate *cis*-regulatory elements, such as a distal enhancer-like element (dELS), on one coordinate axis. Within a gene, transcripts (tx1–tx3) use exons in different combinations. ENCODE-rE2G contributes links from enhancers to their target genes. Right, the resulting index. Genes, regulatory elements and enhancers are spatial keys in the leaves of the interval B+ tree, and enhancer–gene links are edges between them. Transcripts and exons are external keys that are reached from their gene through graph traversal, and the exons of a transcript are chained in transcription order by edges labelled with the transcripts that use them.

Over this grove, a single query interleaves coordinate lookup with edge traversal. For example, “which enhancers regulate *MYC* in K562, and which of them lie in a distal enhancer-like cCRE?” resolves the gene on the interval layer, follows its `regulated_by` edges on the overlay to the elements linked to it in that biosample, and intersects each element back against the cCRE intervals — all in one pass over one index (Fig. 1c). The same result from existing tools requires a join across separate stores: an intersection against the cCRE BED in one tool, an export, a lookup of the enhancer–gene table in another, and a gene-structure query in a third, with each join keyed on a different identifier vocabulary and no shared coordinate semantics between them. Because edges may connect keys within an index, across indices, or to purely relational entities that belong to no tree, `genogrove` expresses gene→transcript→exon containment, exon order, and enhancer↔gene regulation over the same intervals without duplicating coordinate data.

#### Copy number and expression near distal rearrangements

We asked whether tumours with a distal rearrangement near a gene express that gene more highly than other tumours of the same cohort (Fig. 4a). Both regulatory changes and increased gene dosage could contribute to such an association. We used fixed programs to join structural variants, expression and copy number by tumour identifier in the underlying `canopy` tables. The agent did not generate or execute this scan. We classified a tumour as a carrier if a distal junction, either inter-chromosomal or spanning at least 1 Mb, lay within 500 kb of the transcription start site (TSS) and left the gene body intact. We then compared the expression of each gene between the carriers and the remaining tumours of the same cohort (Methods). The 29 cohorts with all three data types comprise 1,212 tumours. Of these cohorts, 25 had at least one testable gene, which gave 36,250 gene × cohort tests over 14,558 genes.

**Figure 4.**
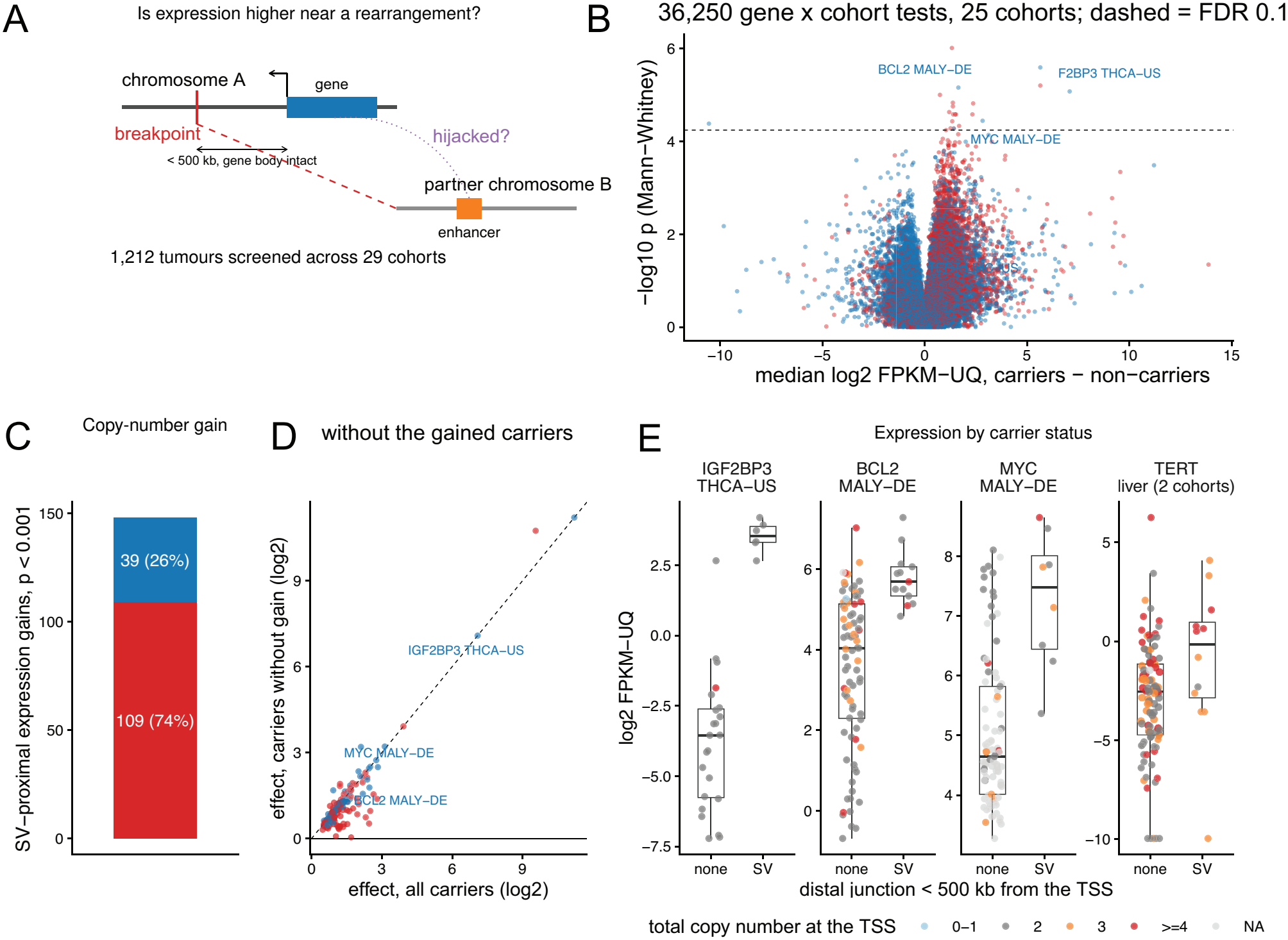
Expression and copy number near distal rearrangements. **(A)** Study design. A tumour is a carrier for a gene when a distal rearrangement junction lies within 500 kb of the transcription start site (TSS) and leaves the gene body intact. Structural variants, RNA-seq and copy number (PCAWG) are joined per tumour, and enhancers (rE2G) and chromatin loops (TCGA HiChIP) annotate the partner region; 1,212 tumours in 29 cohorts, of which 25 had a testable gene, and 14,558 genes. **(B)** Difference in median expression between carriers and non-carriers against significance (two-sided Mann–Whitney U test) for 36,250 gene *×* cohort tests; dashed line, FDR 0.1. Red indicates that at least half of the carriers had total copy number *≥* 4 at the TSS. Blue indicates a smaller fraction. **(C)** Of 148 positive associations at nominal *P <* 0.001, 109 (74%) meet the same copy-number criterion. Colours in B–D use this definition. **(D)** Differences in median expression before and after excluding carriers with gains for the 125 pairs in C with at least one remaining carrier. The diagonal marks equal effects. **(E)** Expression in non-carriers (none) and carriers (SV). Each point represents a tumour, coloured by total copy number at the TSS. The *TERT* panel pools LIHC-US and LIRI-JP for illustration.

At a false discovery rate (FDR) below 0.1, expression was higher in carriers for 20 gene–cohort pairs and lower for one (Fig. 4b). For 16 of the 20 positive associations, at least half of the carriers had a copy-number gain (total copy number ≥ 4 at the TSS). After excluding carriers with gains, 15 of the 20 pairs had fewer than three carriers and could no longer be tested. Of the five retestable pairs, two remained significant at FDR *<* 0.1. For *IGF2BP3* in thyroid cancer, median log_2_ expression was 7.1 units higher in six carriers than in 23 non-carriers. None of the carriers had a gain. In four of the six, the partner breakend lay at the *THADA* locus. *BCL2* in lymphoma was higher in 13 carriers than in 84 non-carriers (difference 1.6), and the partner was the immunoglobulin heavy chain locus in 12 of the 13. *MYC* in lymphoma, with immunoglobulin loci as partners, passed the threshold with all eight carriers (FDR 0.09) but not without the one gained carrier (FDR 0.28). For *IGF2BP3*, all six carriers had a predicted thyroid enhancer and a chromatin loop anchor within 500 kb of the partner breakend. For *BCL2*, 12 of 13 carriers had a predicted enhancer in this window.

We also examined a broader set of 148 positive associations at nominal *P <* 0.001. For 109 (74%), at least half of the carriers had a gain (Fig. 4c). Several neighbouring genes shared junctions in the same tumours, so these counts refer to gene–cohort pairs and may include multiple genes affected by a single event. Of the 109 pairs, 23 had no carriers left after exclusion, 67 had one or two and 19 had at least three. Across the 86 pairs with at least one remaining carrier, the median difference in log_2_ expression fell from 1.22 to 0.99 (Fig. 4d). These effect estimates are descriptive.

For illustration, we pooled the two liver cohorts with expression measurements (LIHC-US and LIRI-JP) for *TERT* (Fig. 4e). Median log_2_ expression was −0.15 in 12 carriers and −2.54 in 104 non-carriers. After excluding the four carriers with a gain, the median in the remaining eight was −2.47. The formal scan tested each cohort separately.

## Discussion

`genogrove` combines coordinate search and graph traversal in a single index. A query can start at a variant, identify overlapping elements and follow regulatory links to genes without exporting intermediate tables. The same operations are available to `canopy`, which generates and executes programs in response to a question. Compared with graph databases such as `Neo4j` (Miller, 2013) and the genomics graph built on it (Feng et al., 2023), the difference is where range queries live: there they require auxiliary indexing over a store with no interval semantics, here they are the native operation of the same structure the edges are layered on. Compared with annotation stores such as `GenomicFeatures` (Law), the relationships are not a fixed parent–child hierarchy but user-defined typed edges, so a new relation is a new layer rather than a new schema.

Agents for biomedical analysis have so far been built around large collections of tools (Huang et al., 2026; Gao et al., 2025) or around the generation of processing pipelines for individual data types (Zhou et al., 2024; Liu et al., 2025). `canopy` differs in what it keeps fixed. The model has three tools and two query primitives, the data are pinned by checksum, and a generated program can read only these data and the files of the user inside a sandbox. What varies between runs is the generated program, and each program is recorded together with its output. An answer can therefore be traced back to the code and the data that produced it, and the recorded programs can be executed again on the same data. This does not make the generation of code deterministic. It limits the reproducibility claim to the executed analysis, which is the part that can be verified.

The tumour analysis illustrates why copy number matters when interpreting expression near rearrangements. Copy-number gains were common among carriers, but the fraction of associations attributable to gene dosage remains uncertain. Excluding carriers with gains reduced the sample size below the testing threshold for 15 of the 20 positive associations. The remaining associations for *IGF2BP3* and *BCL2* warrant closer examination of the partner loci. Proximity to a predicted enhancer alone cannot establish a regulatory mechanism. Natural extensions of the index are a parallel bulk build, edge layers that are stored in one direction and read through the incoming-edge primitive, and further coordinate axes, since transcript and protein positions are reachable by traversing structure that the index already stores. For the agent, the next steps are the retrieval of data sets that are not yet in the catalogue and the replay of a recorded trace without a language model.

### Limitations

The `genogrove` index is built by a single thread, so the construction of a large index is dominated by a serial bulk load. The edge layers for regulatory links and chromatin contacts are stored in both directions, which doubles their edge count. This is a loader convention that predates the incoming-edge primitive. The cohort-specific layers are attached in memory for each session, and the largest cohort takes about 30 s to attach.

The agent inherits the failure modes of code generation. A program that runs without an error can still answer a different question than the one that was asked, and the same question can lead to different programs in different runs. The trace makes such errors visible but does not prevent them. The entries of the catalogue are written by hand, so the agent can use a data set without an entry only when the user supplies it as a file. The current implementation calls the language models of a single provider. We have yet to measure answer accuracy, agreement across independent runs or end-to-end latency across models. The trace supports inspection of a particular analysis. It does not guarantee that a new run will produce the same answer.

The scan for rearrangement-associated expression has limitations of its own. Structural variants, expression and copy number are matched by tumour, but the chromatin loops come from other tumours of the matched type, and 7 of the 25 tested cohorts have no HiChIP data. The 500 kb window and the minimum of three carriers exclude events in single tumours and rewiring over longer distances by design. A copy-number gain is a total copy number of four or more irrespective of ploidy, so a threshold relative to ploidy would reclassify some carriers in tetraploid tumours. Of the consensus copy-number segments, 13.5% did not lift to GRCh38 and 1.3% were dropped because their length changed, and a carrier without a segment at the TSS counts as not gained. Allele-specific expression is under controlled access and was not used, so we cannot show that the gained allele is the rearranged one. Finally, the scan ran as fixed programs and was not generated by the agent.

## Conclusion

`genogrove` stores genomic intervals and the relationships between them in one index, and `canopy` lets a language model query this index with generated code on pinned data and with a recorded execution. The approach is not specific to the layers used here. Any data set that can be expressed as intervals with optional typed edges can be attached in the same way, so that further omics layers extend the questions that can be asked without a change to the index or to the agent.

## Methods

### Interval B+ tree (spatial index layer) with graph overlay

In `genogrove`, the genomic coordinates are organized per chromosome into a separate interval B+ tree. Each interval is a closed range [*start, end*] stored in a leaf together with optional associated data. For a tree of order *k*, each internal node holds up to *k −* 1 separator keys and *k* children, and each leaf holds up to *k −* 1 keys. The leaf nodes are linked into an ordered chain. The internal nodes store an aggregated bounding range over their subtree, so that the range always covers all descendant intervals. A graph overlay links leaf keys held in the trees. For that, each edge connects a source key to a target key, with optional metadata attached. These edges can connect keys within or across chromosomes. In addition, the graph overlay can hold external keys that are not spatially indexed into the tree, and are rather purely part of the traversal alongside indexed keys. Because both layers share the same keys, a single query interleaves range lookups with edge traversals.

#### Construction of the genogrove index

In `genogrove`, three insertion modes are provided: a single insertion of unsorted intervals, which descends and splits as needed; sorted insertion, which appends to the rightmost leaf when the incoming keys exceed every other key already present in the structure; and bulk loading, which builds the tree bottom-up from a sorted set in *O*(*n*).

An index is built in one pass over an input file. Records are parsed from BED, GFF/GTF or SAM/BAM via `htslib` and normalised to the internal coordinate convention (0-based, closed) as they are read, so that the native convention of a format — 1-based inclusive for GFF/GTF, 0-based half-open for BED — never propagates past the parser. Each record is routed to the tree of its index, typically its chromosome, and inserted with the mode appropriate to the input: bulk loading for a coordinate-sorted file, sorted insertion for an append-only stream, and single insertion otherwise. Payload data travel with the interval and remain attached to the leaf key, so a traversal reaching a key also reaches its annotation.

Relationships are supplied alongside the intervals and resolved into edges as the index is built, which is where cross-source identifiers are matched and where unresolvable pairs are counted rather than silently dropped. Both layers are then serialized together, so the built index is a single self-contained artifact: no part of the structure has to be recomputed at load time, and a query process pays only the cost of opening it.

#### The multi-omics index

The index `canopy` queries is one grove over GRCh38 with seven sources attached in the three layer shapes (Fig. 1b). The GENCODE v50 backbone (Mudge et al., 2025) contributes 78,733 genes as indexed keys (20,107 protein-coding, 34,866 lncRNA, 23,760 other biotypes) and, as external keys reachable only by edge, 644,292 transcripts and 1,132,123 exons: 644,292 `contains` edges from gene to transcript, 644,292 `first_exon` edges from transcript to 5^*′*^ exon, and 4,434,092 `next` edges chaining exons in transcription order, each carrying the transcript it belongs to because an exon key is shared by every transcript that uses it. The ENCODE cCRE registry (Moore et al., 2026) contributes 2,348,854 indexed keys (1,469,205 dELS, 249,464 pELS, 47,532 PLS, the remainder CTCF-, TF- and H3K4me3-bound or chromatin-accessible-only elements) and no edges: a median gene overlaps several cCREs, and that overlap is what the tree answers. The pinned artifact therefore holds 4,204,002 keys and 5,722,676 edges.

Five layers are cohort-specific and are attached into the same grove per question. ENCODE-rE2G (Gschwind et al., 2026) adds one indexed key per predicted element and one `regulates`/`regulated_by` edge pair per element–gene link; for the MCF-7 biosample this is 367,422 elements and 506,357 links, attached in 7 s. A median element overlaps two cCREs and only 1.6% overlap none. PCAWG consensus structural variants (Li et al., 2020; The ICGC/TCGA Pan-Cancer Analysis of Whole Genomes Consortium, 2020), lifted once from hg19 to GRCh38, are stored as one `breakpoint_edge` per rearrangement per tumour between the backbone nodes its two breakends fall in: every gene containing a breakend, or, outside all genes, a 1 Mb intergenic bin created on demand at ⌊pos*/*10^6^⌋. Genes are never cut and no derivative chromosome is stored; the exact positions, strands and caller class travel on the edge. For the three breast cohorts (BRCA-US, BRCA-UK, BRCA-EU; 209 tumours) this is 49,930 rearrangements, 74,582 of whose 99,860 breakends lie inside a gene, giving 2,617 bins and 113,140 edges, attached in 4 s. TCGA H3K27ac HiChIP loops (Yost et al., 2025), called by FitHiChIP (Bhattacharyya et al., 2019) at *q* ≤ 0.1 on 10 kb bins, are stored as one `contact_edge` per loop per tumour between two windows. Because FitHiChIP’s anchors form a fixed genome-wide grid — every anchor is 10 kb, starts on a multiple of 10 kb, and no two distinct windows overlap — a window is identified by chromosome and start alone and is inserted as an indexed key the first time any cohort mentions it; across all 69 tumours there are 225,391 such windows, 173,480 of them in TCGA-BRCA alone, and a session that never asks about contacts holds none. No edge joins a window to a gene or cCRE: a window is the unit of evidence, everything finer than 10 kb is inference the layer does not make, and what a window overlaps — a median 8 cCREs and 1 gene — is a spatial query in either direction. Storing that overlap instead would have cost about 17 edges per window. After a breast-cancer question that declares all three layers the grove holds 4,747,521 keys and 11,295,682 edges; the 2,223,576 TCGA-BRCA loops contribute 4,447,152 of those edges and are the largest per-question cost (about 30 s to attach, against 1–10 s for the other cohorts).

PCAWG gene expression is stored as one external node per gene per cohort that is linked to the gene, with the values keyed by the whole-genome sequencing aliquot of the tumour (29 cohorts, 1,212 tumours, 51,223 genes). PCAWG consensus copy number is stored as one indexed `cn_segment` key per segment per tumour, with total, major and minor copy number in the payload (47 cohorts, 2,748 tumours, 815,575 segments). Both layers carry the sample identifier of the structural variants, so the three can be joined per tumour.

### Serialization and command-line interface

Both layers serialize together into a single zlib-compressed index that is built once and reloaded for repeated querying; the graph overlay is written as a flat list of source/target key references with optional metadata. The CLI exposes two subcommands: `idx` reads a BED or GFF/GTF file (optionally with a `–links` file) and writes the compressed index, and `intersect` reports overlaps between a query file and either a target file or a prebuilt index. The serialized file carries a format version in its header, which is checked on load so that an index written by an older build is rejected rather than misread.

### Data layers and the resource catalogue

All layers are pinned in a curated catalogue: each entry names an immutable release, its download URL and its `sha256`, so a run resolves data by name and never by URL, and a resolved file is verified before use. We used GENCODE v50 comprehensive annotation (GRCh38) (Mudge et al., 2025) as the backbone (genes, transcripts and exons, with CDS records folded onto their exons), the ENCODE Registry of cCREs V4 (GRCh38; 2,348,854 elements) (Moore et al., 2026) as a node layer, the ENCODE-rE2G enhancer–gene predictions (Gschwind et al., 2026) as an edge layer, consolidated per biosample into a single record set of enhancer–gene links, the PCAWG consensus structural variants (v1.6, ICGC and TCGA open-access portions, 2,748 tumours in 47 project codes) (Li et al., 2020; The ICGC/TCGA Pan-Cancer Analysis of Whole Genomes Consortium, 2020) as an edge layer per tumour cohort, and the TCGA H3K27ac HiChIP FitHiChIP loop calls (69 tumours, 15 projects, GRCh38) (Yost et al., 2025) as an edge layer per tumour cohort. PCAWG gene expression and consensus copy number were obtained from the UCSC Xena PCAWG hub and are attached per tumour cohort. The PCAWG structural variant calls were lifted from hg19 to GRCh38 once at build time and the lifted tarballs re-hosted and pinned, with the hg19 originals pinned as build inputs; the HiChIP originals are pinned by their GDC file identifiers and `sha256`, and the per-project tables derived from them are pinned as a single re-hosted artifact.

Each catalogue entry declares its coordinate axis, its shape (payload, node or edge), the payload keys its records carry, and the condition under which a question implicates it; the agent reads these declarations to select layers and the host uses them to attach records. Every loader normalises to the internal `GenomicCoordinate` convention (0-based, closed) at ingest — GENCODE GFF3 is 1-based inclusive, the cCRE and rE2G BED files 0-based half-open — so that no downstream code, and in particular no generated code, ever performs a coordinate conversion. Edge layers materialise both directions at load time, so a traversal from an element to its target and from a gene to its elements are both single hops.

Because every cross-source link is a join that can silently drop rows, we recorded the genome build per resource and refused edges between mismatched builds, normalised chromosome naming, matched gene identifiers on unversioned ENSG accessions while retaining the full versioned string in the payload, and counted the unresolved fraction of every join.

Static layers (GENCODE, cCREs) are baked into the distributed index. The five cohort-specific layers are resolved per question from the tissue word it names (Supplementary Section S2): the enhancer–gene links are stored as two coordinate-sorted, `bgzip`-compressed tables per biosample — one keyed by element coordinate, one by target-gene transcription start site — each with a `tabix` index; the structural variants as one plain table per project code extracted from the pinned tarballs; the chromatin loops as one plain table per TCGA project; and expression and copy number as one table per project code. Each is attached additively into the warm grove of the session, edges carry their cohort and tumour, and the generated program receives the cohorts of the current question as five lists (`COHORTS`, `SV_COHORTS`, `HICHIP_COHORTS`, `EXPRESSION_COHORTS`, `CN_COHORTS`) it must filter on.

### The canopy agent

`canopy` uses the Anthropic API with a limit of 16,000 output tokens per turn. The system prompt documents the `genogrove` Python API and the rules for queries, and it contains the layer descriptions that are generated from the catalogue. The model has three tools. `attach` places the layers of the named cohorts into the index, `build` runs a program that may insert the files of the user, and `run` executes a program against the index, which is read-only for this tool. Each program runs in a separate process with an import allow-list (`pygenogrove` and compute-only modules), no network access, read access restricted to the pinned data and the files of the user, and default limits of 30 s wall-clock time, 4 GB memory and 256 kB output per stream. The model receives the first 100 lines of each output and the number of omitted lines, whereas the host keeps the complete output. An error is returned to the model in the same way, so that it can correct the program in a later turn. A reply without a tool call is the answer. After eight turns without an answer, or when a reply is cut off by the token limit, `canopy` abstains. Every tool call is recorded with its input and its complete output, and this trace can be written to a file together with the answer. The run manifest records the resolved data and library build. The generated programs and their outputs document the execution associated with a given answer.

### Benchmarking

We evaluated `genogrove` against `bedtools` (Quinlan and Hall, 2010), `bedtk` (Li and Rong, 2021), `AIList` (Feng et al., 2019) and `GIGGLE` (Layer et al., 2018) using the interval-data testing framework `segmeter` (Schäfer and Yang, 2025), measuring wall-clock query runtime on simulated interval sets spanning several orders of magnitude, with three repeats per configuration on a laptop under emulation. For the spatial comparison no edges were loaded, so the grove is exercised purely as an interval index. In the basic data set, each positive query overlaps exactly one reference interval (perfect, partial at either end, enclosing or contained), and each negative query lies in a gap between reference intervals and overlaps none. In the complex data set, each query overlaps between two and *n* reference intervals.

### Scan for rearrangement-associated expression

Gene expression and copy number of the PCAWG tumours were obtained from the UCSC Xena PCAWG hub. Expression is the PCAWG RNA-seq quantification (FPKM-UQ, averaged over the TopHat2 and STAR alignments) as log_2_(*x* + 0.001). Copy number is the PCAWG consensus segmentation, which we lifted from hg19 to GRCh38. Both were split by project code and keyed by the whole-genome sequencing aliquot of the tumour, which is the sample identifier that the structural variants carry. The scan covered the 29 project codes with expression, structural variants and copy number (1,212 tumours) and the protein-coding and lncRNA genes of GENCODE v50.

From the consensus structural variants we kept distal junctions, defined as inter-chromosomal junctions and intra-chromosomal junctions that span at least 1 Mb. We removed junctions that were present in more than one tumour of a cohort with both breakends in the same 100 bp bins, as probable artefacts or germline variants. We also removed junctions with a breakend in a cluster, defined as more than six further breakends of the same tumour within 2 Mb, to exclude amplicons and chromothripsis. A tumour was a carrier for a gene when a breakend of a remaining junction lay within 500 kb of the transcription start site (TSS) and neither breakend of that junction lay inside the gene body. The non-carriers were all other tumours of the same cohort with expression and structural variant calls.

A gene was tested in a cohort when at least three carriers and ten non-carriers had expression values, and when the median expression of at least one of the two groups was −1 or higher. Carriers and non-carriers were compared with a two-sided Mann–Whitney U test, and the effect was the difference between the group medians. *P* values were adjusted over all gene × cohort tests with the Benjamini–Hochberg procedure. Tests were possible in 25 cohorts. A carrier had a copy-number gain when the consensus segment that covers the TSS had a total copy number of four or more, and a carrier without a segment at the TSS counted as not gained. The test was repeated without the gained carriers when at least three carriers remained, and the non-carrier group was unchanged. We applied the Benjamini–Hochberg procedure separately to the 19,216 retestable pairs. For each carrier of a significant gene we recorded the ENCODE-rE2G enhancers of the matched tissue (score of at least 0.5) and the H3K27ac HiChIP loop anchors of the matched TCGA project within 500 kb of the partner breakend.

All statistics in Fig. 4 come from fixed programs applied to the per-cohort tables. Separate, manually specified programs in the `canopy` sandbox illustrated how to retrieve records for *IGF2BP3, BCL2* and *TERT* from the index. These examples used different cohort or sample selection and omitted the shared-junction and breakpoint-cluster filters. We excluded their outputs from the scan and figure.

### Implementation and availability

`genogrove` is implemented in C++20 and reads standard genomic formats (BED, GFF/GTF, SAM/BAM) via `htslib`. It is distributed as a library with bindings to `C/C++`, Rust, R and `Python` and as a command-line toolkit. `canopy` is implemented in Python on top of the `pygenogrove` bindings. All three are available under GPL-3.0-or-later: `genogrove` at https://github.com/genogrove/genogrove, the Python bindings at https://github.com/genogrove/pygenogrove and canopy at https://github.com/genogrove/canopy.

## Supplementary information

Supplementary Table S1 (the layers held in the index) and Supplementary Section S2 with Supplementary Tables S2–S4 (cohort resolution and the cohort tables).

## Declarations

### Ethics approval and consent to participate

Not applicable.

### Consent for publication

Not applicable.

### Data availability

All datasets used are public and pinned by release and checksum in the resource catalogue distributed with `canopy`: GENCODE v50 comprehensive annotation (GRCh38) (Mudge et al., 2025), the ENCODE Registry of candidate *cis*-regulatory elements V4 (GRCh38) (Moore et al., 2026), the ENCODE-rE2G enhancer–gene predictions (Gschwind et al., 2026), the PCAWG consensus structural variants, gene expression and consensus copy number (Li et al., 2020; The ICGC/TCGA Pan-Cancer Analysis of Whole Genomes Consortium, 2020) (expression and copy number from the UCSC Xena PCAWG hub), and the TCGA H3K27ac HiChIP loop calls (Yost et al., 2025).

### Materials availability

Not applicable.

### Code availability

`genogrove` is available at https://github.com/genogrove/genogrove, its Python bindings (`pygenogrove`) at https://github.com/genogrove/pygenogrove and `canopy` at https://github.com/ genogrove/canopy, all under GPL-3.0-or-later.

### Author contributions

R.A.S. designed and implemented the software. Y.L. performed the benchmarks and code review. R.Y. acquired funding and supervised the project. R.A.S. and R.Y. wrote the manuscript. All authors read and approved the final manuscript.

## Bibliography

Argelaguet, R., Arnol, D., Bredikhin, D., Deloro, Y., Velten, B., Marioni, J. C., and Stegle, O. MOFA+: a statistical framework for comprehensive integration of multi-modal single-cell data. Genome Biol., 21(1):111, Dec. 2020. doi: 10.1186/s13059-020-02015-1.

Bhattacharyya, S., Chandra, V., Vijayanand, P., and Ay, F. Identification of significant chromatin contacts from HiChIP data by FitHiChIP. Nat. Commun., 10:4221, Sept. 2019. doi: 10.1038/s41467-019-11950-y.

Dixon, J. R., Xu, J., Dileep, V., Zhan, Y., Song, F., Le, V. T., Yardımcı, G. G., Chakraborty, A., Bann, D. V., Wang, Y., Clark, R., Zhang, L., Yang, H., Liu, T., Iyyanki, S., An, L., Pool, C., Sasaki, T., Rivera-Mulia, J. C., Ozadam, H., Lajoie, B. R., Kaul, R., Buckley, M., Lee, K., Diegel, M., Pezic, D., Ernst, C., Hadjur, S., Odom, D. T., Stamatoyannopoulos, J. A., Broach, J. R., Hardison, R. C., Ay, F., Noble, W. S., Dekker, J., Gilbert, D. M., and Yue, F. Integrative detection and analysis of structural variation in cancer genomes. Nat. Genet., 50:1388–1398, Oct. 2018. doi: 10.1038/s41588-018-0195-8.

Feng, J., Ratan, A., and Sheffield, N. C. Augmented Interval List: a novel data structure for efficient genomic interval search. Bioinformatics, 35(23):4907–4911, Dec. 2019. doi: 10.1093/bioinformatics/btz407.

Feng, F., Tang, F., Gao, Y., Zhu, D., Li, T., Yang, S., Yao, Y., Huang, Y., and Liu, J. GenomicKB: a knowledge graph for the human genome. Nucleic Acids Res., 51(D1):D950–D956, Jan. 2023. doi: 10.1093/nar/gkac957.

Feng, B., Walther, P., Zhang, L., Coyle, R. A., Kim, S., Mandal, A., Zhang, Z., Papidocha, S. M., Kelmanson, A., Segura, D. M., Thakur, S., Pal, S. C., Bernales, V., Gao, W., Yang, X., Cong, L., Schwaller, P., Aspuru-Guzik, A., and Zheng, Z. Agentic AI systems for scientific discovery. Nat. Rev. Methods Primers, 6(81):81, Oct. 2026. doi: 10.1038/s43586-026-00534-y.

Gao, S., Fang, A., Huang, Y., Giunchiglia, V., Noori, A., Schwarz, J. R., Ektefaie, Y., Kondic, J., and Zitnik, M. Empowering biomedical discovery with AI agents. Cell, 187(22):6125–6151, Oct. 2024. doi: 10.1016/j.cell.2024.09.022.

Gao, S., Zhu, R., Sui, P., Kong, Z., Aldogom, S., Huang, Y., Noori, A., Shamji, R., Parvataneni, K., Tsiligkaridis, T., and Zitnik, M. ToolUniverse: An open platform for democratizing AI scientists. arXiv, Sept. 2025. doi: 10.48550/arXiv.2509.23426.

Gschwind, A. R., Mualim, K. S., Karbalayghareh, A., Sheth, M. U., Dey, K. K., Jagoda, E., Nurtdinov, R. N., Xi, W., Tan, A. S., Galante, J., Jones, H., Ma, X. R., Yao, D., Amgalan, D., Ray, J., Munger, C. J., Nasser, J., Avsec, Ž., James, B. T., Shamim, M. S., Durand, N. C., Rao, S. S. P., Mahajan, R., Doughty, B. R., Andreeva, K., Ulirsch, J. C., Fan, K., Perez, E. M., Nguyen, T. C., Kelley, D. R., Finucane, H. K., Moore, J. E., Weng, Z., Kellis, M., Bassik, M. C., Ustun, B., Price, A. L., Beer, M. A., Guigó, R., Stamatoyannopoulos, J. A., Lieberman Aiden, E., Greenleaf, W. J., Leslie, C. S., Steinmetz, L. M., Kundaje, A., and Engreitz, J. M. An encyclopedia of human enhancer–gene regulatory interactions. Nature, 657:179–190, July 2026. doi: 10.1038/s41586-026-10781-4.

Guil, S. and Esteller, M. RNA–RNA interactions in gene regulation: the coding and noncoding players. Trends Biochem. Sci., 40(5):248–256, May 2015. doi: 10.1016/j.tibs.2015.03.001.

Huang, K., Zhang, S., Wang, H., Qu, Y., Lu, Y., Li, R., Roohani, Y., Qiu, L., Cao, S., Li, G., Zhang, J., Yin, D., Wierenga, R., Kavi, D., Liu, S., She, T., Marwaha, S., Carter, J. N., Zhou, X., Wheeler, M. T., Bernstein, J. A., Wang, M., He, P., Zhou, J., Snyder, M. P., Cong, L., Regev, A., and Leskovec, J. Autonomous biomedical research with an artificial intelligence agent. Science, 393(6813):eadz4351, Aug. 2026. doi: 10.1126/science.adz4351.

Layer, R. M., Pedersen, B. S., DiSera, T., Marth, G. T., Gertz, J., and Quinlan, A. R. GIGGLE: a search engine for large-scale integrated genome analysis. Nat. Methods, 15:123–126, Feb. 2018. doi: 10.1038/nmeth.4556.

Li, H. and Rong, J. Bedtk: finding interval overlap with implicit interval tree. Bioinformatics, 37(9):1315–1316, June 2021. doi: 10.1093/bioinformatics/btaa827.

Li, Y., Roberts, N. D., Wala, J. A., et al. Patterns of somatic structural variation in human cancer genomes. Nature, 578:112–121, Feb. 2020. doi: 10.1038/s41586-019-1913-9.

Liu, H., Li, Y., and Wang, H. GenoMAS: Guided Multi-Agent Programming for Scientific Discovery from Genomic Data. arXiv, July 2025. doi: 10.48550/arXiv.2507.21035.

Lun, A. T. L., Perry, M., and Ing-Simmons, E. Infrastructure for genomic interactions: Bioconductor classes for Hi-C, ChIA-PET and related experiments. F1000Research, 5(950): 950, June 2016. doi: 10.12688/f1000research.8759.2.

Miller, J. J. Graph Database Applications and Concepts with Neo4j. In Proceedings of the Southern Association for Information Systems Conference, Atlanta, GA, USA, 2013. URL https://aisel.aisnet.org/sais2013/24.

Moore, J. E., Pratt, H. E., Fan, K., et al. An expanded registry of candidate cis-regulatory elements. Nature, Jan. 2026. doi: 10.1038/s41586-025-09909-9.

Mudge, J. M., Carbonell-Sala, S., Diekhans, M., Martinez, J. G., Hunt, T., Jungreis, I., Loveland, J. E., Arnan, C., Barnes, I., Bennett, R., Berry, A., Bignell, A., Cerdán-Vélez, D., Cochran, K., Cortés, L. T., Davidson, C., Donaldson, S., Dursun, C., Fatima, R., Hardy, M., Hebbar, P., Hollis, Z., James, B. T., Jiang, Y., Johnson, R., Kaur, G., Kay, M., Mangan, R. J., Maquedano, M., Gómez, L. M., Mathlouthi, N., Merritt, R., Ni, P., Palumbo, E., Perteghella, T., Pozo, F., Raj, S., Sisu, C., Steed, E., Sumathipala, D., Suner, M.-M., Uszczynska-Ratajczak, B., Wass, E., Yang, Y. T., Zhang, D., Finn, R. D., Gerstein, M., Guigó, R., Hubbard, T. J. P., Kellis, M., Kundaje, A., Paten, B., Tress, M. L., Birney, E., Martin, F. J., and Frankish, A. GENCODE 2025: reference gene annotation for human and mouse. Nucleic Acids Res., 53(D1):D966–D975, Jan. 2025. doi: 10.1093/nar/gkae1078.

Neph, S., Kuehn, M. S., Reynolds, A. P., Haugen, E., Thurman, R. E., Johnson, A. K., Rynes, E., Maurano, M. T., Vierstra, J., Thomas, S., Sandstrom, R., Humbert, R., and Stamatoyannopoulos, J. A. BEDOPS: high-performance genomic feature operations. Bioinformatics, 28(14):1919–1920, July 2012. doi: 10.1093/bioinformatics/bts277.

Popay, T. M. and Dixon, J. R. Coming full circle: On the origin and evolution of the looping model for enhancer–promoter communication. J. Biol. Chem., 298(8), Aug. 2022. doi: 10.1016/j.jbc.2022.102117.

Quinlan, A. R. and Hall, I. M. BEDTools: a flexible suite of utilities for comparing genomic features. Bioinformatics, 26(6):841–842, Mar. 2010. doi: 10.1093/bioinformatics/btq033.

Ramos, M., Schiffer, L., Re, A., Azhar, R., Basunia, A., Rodriguez, C., Chan, T., Chapman, P., Davis, S. R., Gomez-Cabrero, D., Culhane, A. C., Haibe-Kains, B., Hansen, K. D., Kodali, H., Louis, M. S., Mer, A. S., Riester, M., Morgan, M., Carey, V., and Waldron, L. Software for the Integration of Multiomics Experiments in Bioconductor. Cancer Res., 77 (21):e39–e42, Nov. 2017. doi: 10.1158/0008-5472.CAN-17-0344.

Rohart, F., Gautier, B., Singh, A., and Cao, K.-A. L. mixOmics: An R package for ‘omics feature selection and multiple data integration. PLoS Comput. Biol., 13(11):e1005752, Nov. 2017. doi: 10.1371/journal.pcbi.1005752.

Schäfer, R. A. and Voß, B. RNAnue: efficient data analysis for RNA–RNA interactomics. Nucleic Acids Res., 49(10):5493–5501, June 2021. doi: 10.1093/nar/gkab340.

Schäfer, R. A. and Yang, R. A comprehensive benchmark of tools for efficient genomic interval querying. Briefings Bioinf., 26(4):bbaf379, July 2025. doi: 10.1093/bib/bbaf379.

Schäfer, R. A., Li, Y., Fry, J., and Yang, R. Analysis of isoform complexity in pan-transcriptome graphs with atroplex. bioRxiv, page 2026.06.30.735696, July 2026.

Schönberger, B., Schaal, C., Schäfer, R., and Voß, B. RNA interactomics: recent advances and remaining challenges. F1000Research, 7(1824):1824, Nov. 2018. doi: 10.12688/f1000research.16146.1.

The ICGC/TCGA Pan-Cancer Analysis of Whole Genomes Consortium. Pan-cancer analysis of whole genomes. Nature, 578:82–93, Feb. 2020. doi: 10.1038/s41586-020-1969-6.

Xu, B., Meng, Y., and Jin, Y. RNA structures in alternative splicing and back-splicing. WIREs RNA, 12(1):e1626, Jan. 2021. doi: 10.1002/wrna.1626.

Yost, K. E., Zhao, Y., Hung, K. L., et al. Three-dimensional genome landscape of primary human cancers. Nat. Genet., 57:1189–1200, May 2025. doi: 10.1038/s41588-025-02188-0.

Zhou, J., Zhang, B., Li, G., Chen, X., Li, H., Xu, X., Chen, S., He, W., Xu, C., Liu, L., and Gao, X. An AI Agent for Fully Automated Multi-Omic Analyses. Adv. Sci., 11(44):2407094, Nov. 2024. doi: 10.1002/advs.202407094.

