## supplementary for "An agentic AI system for reproducible multi-omics-based discovery"

### Supplementary Information

#### S1. Composition of the index

Table S1 lists the layers held in the index, their shape and their scale.

**Table S1. Layers held in the grove.** Static layers are baked into the pinned index; cohort-specific layers are attached per question into the same grove. All layers lie on the genomic axis of GRCh38.

| Layer | Source | Shape in the grove | Scale | Load |
| --- | --- | --- | --- | --- |
| Gene structure | GENCODE v50 | genes as indexed keys; transcripts and exons as external keys; `contains`, `first_exon`, `next` edges | 78,733 genes; 644,292 transcripts; 1,132,123 exons; 5.72 M edges | pinned |
| Candidate regulatory elements | ENCODE cCRE registry V4 | indexed keys, no edges; overlap is answered by the tree | 2,348,854 elements | pinned |
| Enhancer–gene links | ENCODE-rE2G | indexed element keys; one `regulates`/`regulated_by` edge pair per link, score on the edge | 369 biosamples; MCF-7: 367,422 elements, 506,357 links | per biosample |
| Structural variants | PCAWG consensus SV, lifted from hg19 to GRCh38 | one `breakpoint_edge` per SV per tumour between the containing genes or on-demand 1 Mb bins; sample, positions and class on the edge | 47 cohorts; 2,748 tumours; 309,120 SVs | per cohort |
| Chromatin contacts | TCGA H3K27ac HiChIP, FitHiChIP $q \leq 0.1$ | 10 kb windows as indexed keys on first use; one `contact_edge` per loop per tumour; no window→gene edges | 15 cohorts; 69 tumours; 7,733,631 loops; 225,391 windows | per cohort |
| Gene expression | PCAWG-3 RNA-seq, $\log_2$ FPKM-UQ | one external node per gene per cohort hung off the gene; values keyed by WGS aliquot id | 29 cohorts; 1,212 tumours; 51,223 genes | per cohort |
| Copy number | PCAWG-11 consensus segments, lifted from hg19 to GRCh38 | one indexed `cn_segment` per segment per tumour; total, major and minor copy number in the payload | 47 cohorts; 2,748 tumours; 815,575 segments | per cohort |

#### S2. Cohort resolution: how one tissue word selects the cohort-specific layers

Five of the layers `canopy` attaches are cohort-specific: ENCODE-rE2G enhancer–gene predictions exist per biosample, PCAWG consensus structural variants, gene expression and consensus copy number per tumour cohort, and TCGA H3K27ac HiChIP chromatin loops per TCGA project. A question names a tissue in ordinary words, and the host must turn that word into the exact key each layer is indexed by. This note records the catalogues involved, the order in which a word is resolved, and every pairing of a word with a biosample and a set of tumour cohorts, because each such pairing is a curatorial judgement that a reader may wish to inspect or disagree with. The tables below are generated from the data files shipped in the package (`data/cohorts.tsv`, `data/pcawg_cohorts.tsv`, `data/hichip_cohorts.tsv`, `data/expression_cohorts.tsv`, `data/cn_cohorts.tsv`, `data/encode_re2g_catalog.tsv`) rather than transcribed, so they cannot drift from the code that uses them.

##### The catalogues

**ENCODE-rE2G biosamples.** The enhancer layer is indexed by ENCODE biosample, identified by its ontology term (EFO for cell lines and diseases, UBERON for tissues, CL for cell types). The catalogue holds 369 biosamples covered by ENCODE-rE2G, each with one or more replicate prediction models; the consolidated per-biosample link tables are pinned per file by `sha256`.

**PCAWG structural-variant cohorts.** The SV layer is indexed by ICGC project code. PCAWG released its consensus SV calls per tumour aliquot with no tissue in the open files; the cohort of an aliquot comes from the PCAWG sample sheet (pinned), which maps every one of the 2,748 aliquots with consensus SV calls to one of 47 project codes (Table S3). A project code names a tumour type and the contributing country or consortium, so a tissue is usually several cohorts: breast carcinoma is BRCA-US (TCGA), BRCA-UK and BRCA-EU, which differ in enrolment and sequencing centre rather than disease. A few groups do differ in disease and are annotated as such in the bridge (EOPC-DE is early-onset prostate cancer; PAEN-AU and PAEN-IT are pancreatic neuroendocrine tumours; PBCA-DE paediatric brain tumours; LAML-KR acute myeloid leukaemia and CMDI-UK myelodysplasia beside the K562 chronic myeloid leukaemia line). The calls were lifted from hg19 to GRCh38 once, at build time, with the orientation of a breakend flipped where its chain block is reversed between assemblies (778 of 309,120 records); the lifted tarballs are pinned and the hg19 originals are pinned as build inputs, so the derivation is reproducible.

**TCGA HiChIP cohorts.** The contact layer is indexed by TCGA project. The H3K27ac HiChIP release of 69 primary tumours (Yost et al., 2025) ships one FitHiChIP loop file per tumour ($q \leq 0.1$, 10 kb bins, GRCh38) and a manifest mapping each file to its TCGA project, case and aliquot; the 69 tumours fall into 15 projects of 2 to 13 tumours each (Table S4). The two GDC originals are pinned by file identifier and `sha256`; a build-time script derives one loop table per project (7,733,631 loops in all) and the derived tables are pinned as one re-hosted artifact. The matched structural variants of the same tumours are controlled-access, so the contact layer is paired with PCAWG by cohort, never by tumour.

**PCAWG expression and copy-number cohorts.** Both layers are indexed by ICGC project code, like the SV layer, and their values are keyed by the same tumour aliquot. Consensus copy number exists for all 47 cohorts (2,748 tumours) and RNA-seq for 29 of them (1,212 tumours). A term therefore resolves to the same project codes as for structural variants, restricted to the cohorts that have the layer, and the host reports the cohorts for which it has none.

**The bridge.** `data/cohorts.tsv` (Table S2) maps a tissue or disease term, plus the aliases a question may use, to one rE2G biosample, to the PCAWG project codes of that tissue, and to its TCGA HiChIP projects. Its convention: a plain tissue word (*liver*) maps to the normal-tissue biosample, so an enhancer-only question about liver means liver tissue; the disease word (*liver cancer*, *HCC*) maps to a cancer cell line (HepG2); both carry the same tumour cohorts, so a structural-variant or contact question resolves identically under either word. Where ENCODE-rE2G has no comparable biosample (bone and soft tissue, head and neck, biliary) the term loads only structural variants and the host reports that no enhancers were attached; where PCAWG has no cohort (myeloma) the term loads only enhancers; *adrenal* loads only contacts, since neither rE2G nor PCAWG covers the adrenal cortex. Every one of the 47 PCAWG cohorts and of the 15 HiChIP projects is reachable from at least one term; 26 of the 369 rE2G biosamples appear in the bridge, the rest being selectable by their own name or ontology id, for the enhancer layer alone.

#### Resolution order

Each term the model passes to the `attach` tool, or the user passes (`-cohort`), is resolved in this order, and the first match wins:

1. a layer key written as such — an ENCODE ontology id, a PCAWG project code or a TCGA project — resolves that one layer directly;

2. an exact ENCODE biosample name resolves that biosample; if a bridge row carries the same word, its PCAWG cohorts come along (the bridge is constrained, by a test, to name that very biosample for any word that is also a biosample name, so the two never disagree);

3. a bridge term or alias resolves every layer as the row states;

4. a case-insensitive substring of an ENCODE biosample name resolves the most-replicated such biosample, for the enhancer layer alone.

A term matching nothing loads nothing, and the host says so; it never substitutes another tissue. When no tissue is named, an enhancer question falls back to the LNCaP prostate-cancer biosample and the output is marked as such; a structural-variant or contact question has no default, because there is no tumour cohort that could honestly stand in for “no tissue named”.

The resolved keys are handed to the generated program as five lists, `COHORTS` (ENCODE ontology ids), `SV_COHORTS`, `EXPRESSION_COHORTS` and `CN_COHORTS` (PCAWG project codes) and `HICHIP_COHORTS` (TCGA projects). Because an interactive session keeps every cohort attached so far in one index, the program is instructed to filter on these lists, and every emitted row carries the cohort it came from, so a reader can always see which pairing an answer rests on.

#### What a pairing does and does not claim

A cell line is not a tumour cohort and a normal-tissue biosample is not a tumour. The bridge asserts only that the two are the obvious counterparts for a tissue word, and the *Note* column states the nature of each counterpart (*MCF-7 (ER+ luminal line) vs mixed-subtype cohorts*). The layers are never merged by that pairing: enhancer evidence stays on the enhancer–gene edge under the biosample id, structural-variant evidence on the breakpoint edge under the project code and tumour id, contact evidence on the contact edge under the TCGA project and tumour id, expression and copy number under the project code and tumour id, and a question that compares them does so explicitly.

**Table S2.** The cohort bridge (`data/cohorts.tsv`). One row per term a question may name; *aliases* are the other words that resolve to the row. *rE2G* is the ENCODE biosample the term maps to for the enhancer layer (ontology id, biosample name, number of rE2G replicate models in parentheses); *PCAWG* the ICGC project codes it maps to for the structural-variant layer; *HiChIP* the TCGA projects it maps to for the contact layer. A plain tissue word maps to the tissue biosample where ENCODE-rE2G has one; a disease word to a cancer cell line. *Note* records what each pairing compares. A dash means the layer has nothing comparable.

| Term | Aliases | rE2G biosample | PCAWG cohorts | HiChIP | Note |
| --- | --- | --- | --- | --- | --- |
| breast | mammary | UBERON:0008367 breast epithelium (2) | BRCA-US, BRCA-UK, BRCA-EU | TCGA-BRCA | breast epithelium (tissue) |
| breast cancer | breast carcinoma; breast tumour; breast tumor | EFO:0001203 MCF-7 (7) | BRCA-US, BRCA-UK, BRCA-EU | TCGA-BRCA | MCF-7 (ER+ luminal line) vs mixed-subtype cohorts |
| prostate | | UBERON:0002367 prostate gland (1) | PRAD-CA, PRAD-UK, PRAD-US, EOPC-DE | TCGA-PRAD | prostate gland (tissue) |
| prostate cancer | prostate carcinoma; prostate tumour; prostate tumor | EFO:0005726 LNCaP clone FGC (3) | PRAD-CA, PRAD-UK, PRAD-US, EOPC-DE | TCGA-PRAD | LNCaP (androgen-sensitive line); EOPC = early-onset |
| liver | hepatic | UBERON:0002107 liver (2) | LIRI-JP, LIHC-US, LICA-FR, LINC-JP | TCGA-LIHC | liver (tissue) |
| liver cancer | hepatocellular; HCC; hepatocellular carcinoma | EFO:0001187 HepG2 (2) | LIRI-JP, LIHC-US, LICA-FR, LINC-JP | TCGA-LIHC | HepG2 (hepatoblastoma-derived line) |
| lung | pulmonary | UBERON:0002048 lung (14) | LUAD-US, LUSC-US | TCGA-LUAD, TCGA-LUSC | lung (tissue) |
| lung cancer | NSCLC; lung adenocarcinoma; lung carcinoma | EFO:0001086 A549 (14) | LUAD-US, LUSC-US | TCGA-LUAD, TCGA-LUSC | A549 (adenocarcinoma line) also stands in for squamous LUSC |
| colon | colorectal; bowel; rectal | UBERON:0001157 transverse colon (4) | COAD-US, READ-US | TCGA-COAD | transverse colon (tissue) |
| colon cancer | colorectal cancer; colorectal carcinoma; CRC | EFO:0002824 HCT116 (16) | COAD-US, READ-US | TCGA-COAD | HCT116 (colon carcinoma line) |
| pancreas | | UBERON:0001264 pancreas (8) | PACA-AU, PACA-CA, PAEN-AU, PAEN-IT | — | pancreas (tissue); PAEN = neuroendocrine, a different tumour |
| pancreatic cancer | pancreatic carcinoma; PDAC | EFO:0002713 Panc1 (1) | PACA-AU, PACA-CA, PAEN-AU, PAEN-IT | — | Panc1 (ductal line, 1 replicate) |
| leukemia | CML; AML; myeloid; blood cancer; leukaemia | EFO:0002067 K562 (8) | LAML-KR, CMDI-UK | — | K562 is CML; LAML is AML and CMDI myelodysplasia — same lineage, different disease |
| lymphoma | B-cell lymphoma; CLL; lymphoid; DLBCL | EFO:0005719 Karpas-422 (1) | MALY-DE, DLBC-US, CLLE-ES | — | Karpas-422 (B-cell lymphoma line, 1 replicate) |
| myeloma | multiple myeloma; plasma cell | EFO:0005724 MM.1S (1) | — | — | MM.1S; PCAWG has no myeloma cohort |
| cervical cancer | cervix; cervical; cervical carcinoma | EFO:0002791 HeLa-S3 (4) | CESC-US | — | HeLa-S3 (cervical adenocarcinoma line); rE2G has no cervix tissue |
| ovary | ovarian; ovarian cancer | UBERON:0000992 ovary (9) | OV-AU, OV-US | — | ovary (tissue); rE2G has no ovarian cancer line |
| stomach | gastric; gastric cancer | UBERON:0000945 stomach (21) | GACA-CN, STAD-US | TCGA-STAD | stomach (tissue); no gastric cancer line in rE2G |

**Table S2** (continued)

| Term | Aliases | rE2G biosample | PCAWG cohorts | HiChIP | Note |
| --- | --- | --- | --- | --- | --- |
| esophagus | esophageal; oesophageal; oesophagus | UBERON:0006920 esophagus squamous epithelium (1) | ESAD-UK | TCGA-ESCA | esophagus squamous epithelium (tissue) vs an adenocarcinoma cohort; TCGA-ESCA mixes both |
| brain | glioma; glioblastoma; CNS; medulloblastoma | UBERON:0000955 brain (16) | GBM-US, LGG-US, PBCA-DE | TCGA-GBM | brain (tissue); PBCA = paediatric brain tumours |
| kidney | renal | UBERON:0002113 kidney (14) | KICH-US, KIRC-US, KIRP-US, RECA-EU | TCGA-KIRC | kidney (tissue) |
| kidney cancer | renal cancer; RCC; renal cell carcinoma | EFO:0000681 RCC (1) | KICH-US, KIRC-US, KIRP-US, RECA-EU | TCGA-KIRC | RCC line (1 replicate) |
| bladder | urothelial; bladder cancer | UBERON:0001255 urinary bladder (1) | BLCA-US | TCGA-BLCA | urinary bladder (tissue) |
| uterus | endometrial; endometrium; uterine | UBERON:0000995 uterus (2) | UCEC-US | TCGA-UCEC | uterus (tissue) |
| thyroid | thyroid cancer | UBERON:0002046 thyroid gland (4) | THCA-US | TCGA-THCA | thyroid gland (tissue) |
| skin | melanoma; cutaneous | CL:0000312 keratinocyte (2) | MELA-AU, SKCM-US | TCGA-SKCM | keratinocyte; melanoma arises from melanocytes, absent from rE2G |
| adrenal | adrenocortical; adrenal cortex; ACC | — | — | TCGA-ACC | no rE2G adrenal biosample and no PCAWG adrenal cohort; HiChIP only |
| bone | sarcoma; osteosarcoma; soft tissue | — | BOCA-UK, SARC-US | — | no bone/soft-tissue biosample in rE2G |
| head and neck | oral; HNSCC; oral cancer | — | HNSC-US, ORCA-IN | — | no matching rE2G biosample |
| biliary | bile duct; cholangiocarcinoma | — | BTCA-SG | — | no matching rE2G biosample |

### Bibliography


Yost, K. E., Zhao, Y., Hung, K. L., et al. Three-dimensional genome landscape of primary human cancers. *Nat. Genet.*, 57:1189–1200, May 2025. doi: 10.1038/s41588-025-02188-0.

**Table S3.** The 47 PCAWG structural-variant cohorts (ICGC project codes): number of tumours with consensus SV calls, number of SV records after liftover to GRCh38, and the bridge terms that load the cohort. Every cohort is reachable from at least one term.

| Project code | Tumours | SVs | Bridge terms |
| --- | ---: | ---: | --- |
| BLCA-US | 23 | 3,244 | bladder |
| BOCA-UK | 63 | 11,733 | bone |
| BRCA-EU | 78 | 8,953 | breast, breast cancer |
| BRCA-UK | 44 | 12,050 | breast, breast cancer |
| BRCA-US | 89 | 28,927 | breast, breast cancer |
| BTCA-SG | 12 | 1,212 | biliary |
| CESC-US | 20 | 1,280 | cervical cancer |
| CLLE-ES | 95 | 557 | lymphoma |
| CMDI-UK | 62 | 102 | leukemia |
| COAD-US | 44 | 3,193 | colon, colon cancer |
| DLBC-US | 7 | 470 | lymphoma |
| EOPC-DE | 68 | 2,908 | prostate, prostate cancer |
| ESAD-UK | 88 | 19,954 | esophagus |
| GACA-CN | 37 | 5,957 | stomach |
| GBM-US | 40 | 4,873 | brain |
| HNSC-US | 44 | 4,645 | head and neck |
| KICH-US | 45 | 958 | kidney, kidney cancer |
| KIRC-US | 37 | 1,917 | kidney, kidney cancer |
| KIRP-US | 33 | 615 | kidney, kidney cancer |
| LAML-KR | 8 | 29 | leukemia |
| LGG-US | 18 | 274 | brain |
| LICA-FR | 6 | 167 | liver, liver cancer |
| LIHC-US | 54 | 7,066 | liver, liver cancer |
| LINC-JP | 28 | 1,731 | liver, liver cancer |
| LIRI-JP | 258 | 18,048 | liver, liver cancer |
| LUAD-US | 37 | 4,438 | lung, lung cancer |
| LUSC-US | 48 | 9,769 | lung, lung cancer |
| MALY-DE | 100 | 5,299 | lymphoma |
| MELA-AU | 69 | 13,513 | skin |
| ORCA-IN | 13 | 479 | head and neck |
| OV-AU | 70 | 18,595 | ovary |
| OV-US | 42 | 10,953 | ovary |
| PACA-AU | 94 | 8,586 | pancreas, pancreatic cancer |
| PACA-CA | 144 | 14,390 | pancreas, pancreatic cancer |
| PAEN-AU | 49 | 597 | pancreas, pancreatic cancer |
| PAEN-IT | 36 | 1,097 | pancreas, pancreatic cancer |
| PBCA-DE | 234 | 2,107 | brain |
| PRAD-CA | 114 | 11,427 | prostate, prostate cancer |
| PRAD-UK | 82 | 19,443 | prostate, prostate cancer |
| PRAD-US | 19 | 928 | prostate, prostate cancer |
| READ-US | 16 | 1,791 | colon, colon cancer |
| RECA-EU | 74 | 971 | kidney, kidney cancer |
| SARC-US | 34 | 21,176 | bone |
| SKCM-US | 37 | 5,824 | skin |
| STAD-US | 38 | 8,642 | stomach |
| THCA-US | 48 | 171 | thyroid |
| UCEC-US | 49 | 8,061 | uterus |

**Table S4.** The 15 TCGA H3K27ac HiChIP cohorts (TCGA projects): number of tumours with FitHiChIP loop calls, number of loops at $q \leq 0.1$ (10 kb bins, GRCh38), and the bridge terms that load the cohort. Every cohort is reachable from at least one term.

| Project | Tumours | Loops | Bridge terms |
| --- | ---: | ---: | --- |
| TCGA-ACC | 5 | 543,919 | adrenal |
| TCGA-BLCA | 4 | 501,421 | bladder |
| TCGA-BRCA | 13 | 2,223,576 | breast, breast cancer |
| TCGA-COAD | 4 | 284,244 | colon, colon cancer |
| TCGA-ESCA | 3 | 652,774 | esophagus |
| TCGA-GBM | 5 | 322,473 | brain |
| TCGA-KIRC | 2 | 54,341 | kidney, kidney cancer |
| TCGA-LIHC | 5 | 193,047 | liver, liver cancer |
| TCGA-LUAD | 4 | 372,718 | lung, lung cancer |
| TCGA-LUSC | 4 | 799,261 | lung, lung cancer |
| TCGA-PRAD | 5 | 135,369 | prostate, prostate cancer |
| TCGA-SKCM | 3 | 398,442 | skin |
| TCGA-STAD | 4 | 567,049 | stomach |
| TCGA-THCA | 4 | 376,210 | thyroid |
| TCGA-UCEC | 4 | 308,787 | uterus |
